# NEST: Spatial transcriptome reconstruction with native gene anchoring and selective graph learning

**DOI:** 10.64898/2026.12.02.770482

**Authors:** Tianyi Liu, Yi He, Hongdong Li, Gaoshi Li, Shaokai Wang

## Abstract

Advances in spatial transcriptomics enable increasingly detailed characterization of cellular states and tissue organization, yet targeted gene panels and sparse detection leave important molecular patterns unobserved. Computational reconstruction can recover missing signals, but direct transfer of reference expression and indiscriminate neighborhood propagation risk introducing artificial patterns or blurring biological differences. Here we present NEST, a unified framework for completing unmeasured genes and reconstructing zero-valued expression. NEST uses reference-derived gene relationships to anchor predictions in measured tissue expression, while selective, community-constrained graph propagation limits information exchange across distinct expression states. Across 51 datasets spanning multiple spatial transcriptomics technologies, NEST achieved leading reconstruction performance. In human lung adenocarcinoma, reciprocal validation on paired Xenium–Visium HD data yielded a median area under the receiver operating characteristic curve (AUC) of 0.801 for panel-missing genes; Visium zero-entry reconstruction increased the median Pearson correlation coefficient (PCC) with Xenium from 0.142 to 0.270 and clustering normalized mutual information (NMI) from 0.332 to 0.410. In STARmap mouse brain, adding predicted marker genes improved cell-type clustering NMI from 0.608 to 0.672. Together, these results highlight NEST’s potential to expand biologically useful information from incomplete spatial measurements.

## 1 Introduction

Spatial transcriptomics (ST) links gene expression to tissue organization, enabling the study of cell identity, spatial domains, and developmental processes [1–3]. However, major ST technologies provide incomplete views of tissue expression. Imaging-based assays offer cellular or subcellular resolution but often measure predefined gene panels, leaving informative markers and expression programs unobserved [4–6]. Sequencing-based assays provide broader gene coverage, but limited capture efficiency and sequencing depth can produce sparse measurements that obscure spatial expression patterns [7–9]. These limitations leave informative molecular patterns partially unobserved, potentially obscuring cellular states and spatially organized gene expression. Computational reconstruction offers an opportunity to recover such information and improve tissue characterization. However, reconstructing more expression does not necessarily yield a more faithful representation of the tissue.

Existing approaches address incomplete spatial expression by integrating external transcriptomic references or exploiting relationships within spatial data. Reference-guided methods, including Tangram, SpaGE, gimVI, and stPlus, use scRNA-seq data to predict genes absent from spatial measurements [10–14], while SpaOTsc, stDiff, and SpaIM explore transport-based and generative strategies [15–17]. Other frameworks incorporate gene and cell networks to refine predictions, as in SPRITE [18], or estimate prediction uncertainty for downstream analyses, as in TISSUE [19]. Although these approaches have advanced spatial expression reconstruction, incorporating additional information introduces potential biases. Reference-derived expression may reflect cellular compositions or molecular states that differ from those of the target tissue, while inappropriate neighborhood propagation may blur expression differences between distinct cellular populations. Consequently, improving reconstruction accuracy alone does not necessarily ensure that biologically meaningful spatial patterns are preserved.

These challenges highlight two fundamental considerations in spatial expression reconstruction: where inferred information originates and how it propagates across tissue locations. External references can provide informative gene relationships without necessarily supplying expression values representative of the target tissue. Similarly, spatial proximity does not always imply molecular similarity, making unrestricted information exchange potentially misleading. An effective reconstruction strategy should therefore leverage complementary information while remaining grounded in the molecular structure observed in the target tissue. This principle applies to two complementary forms of incomplete spatial measurements: genes absent from targeted panels and zero-valued entries of measured genes, the latter of which may reflect either technical nondetection or genuine biological absence.

First, directly transferring reference expression can introduce patterns specific to the reference rather than the target tissue. Reference-derived gene relationships may therefore be useful even when reference expression values should not directly determine spatial predictions. Second, proximity in physical or expression space does not necessarily imply a shared biological state. Broad propagation across these neighborhoods can mix distinct expression populations and obscure spatial differences. These challenges motivate anchoring predictions in native tissue measurements and controlling information exchange according to the expression structure of the target tissue.

Here, we introduce NEST, a unified framework for reference-guided gene completion and reference-free zero-entry reconstruction. Both tasks combine tissue-native gene anchoring with selective graph propagation to regulate the source and exchange of expression information. For gene completion, reference-derived relationships identify informative measured genes, while their native ST expression supports prediction of unmeasured genes, rather than transferred reference values. For zero-entry reconstruction, relationships learned directly from the ST matrix identify native gene neighbors whose similarity-weighted expression initializes zero entries without external reference data. NEST then constructs a community-constrained graph that restricts propagation between inferred expression populations and selectively adds spatial connections for local expression outliers. Graph-guided reconstruction refines the anchored expression within this constrained structure, providing a common strategy adapted to the distinct information available in each task.

We evaluated NEST across 51 spatial transcriptomics datasets, including 23 imaging-based and 28 sequencing-based datasets, together with paired-assay validation, downstream biological analyses, and component ablations. NEST achieved leading reconstruction performance across technologies and masking conditions, ranking first on all four evaluated metrics in eight CosMx datasets. Independent paired Xenium–Visium HD measurements supported both unmeasured-gene prediction (median AUC = 0.801) and zero-entry reconstruction, which increased median PCC with Xenium from 0.142 to 0.270 and clustering NMI from 0.332 to 0.410. In STARmap mouse brain, incorporating unmeasured markers selected from the top ten reference genes per cell type improved cell-type clustering NMI from 0.608 to 0.672, while zebrafish embryo analyses improved spatial-domain identification and developmental ordering. These results support tissue-anchored, selective information propagation as a promising strategy for extending accessible molecular information and improving downstream spatial analysis.

## 2 Methods

### 2.1 Problem Setting and Overview

Let 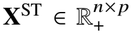 denote expression at *n* spatial locations and **S** their coordinates. NEST addresses two tasks. Panel completion uses a matched scRNA-seq reference to predict genes absent from the spatial panel. Let *P* denote the shared training genes and *Q* the remaining reference genes; held-out targets are excluded from *P* during gene-wise validation. Zero-entry reconstruction uses only measured ST expression and coordinates to estimate expression at input zeros, without assuming that every zero reflects technical nondetection.

NEST combines native gene anchoring with community-constrained reconstruction (Fig. 1). Panel completion initializes unmeasured genes from measured spatial anchors before graph-based reconstruction. Zero-entry reconstruction instead uses related measured genes to preimpute input zeros, without reference mapping. Together, these components control the source of initialized expression and the routes of information propagation within a common framework. Outputs retain original measurements outside the requested panel-completion targets, or retain all nonzero measurements in the default zero-entry task.

**Fig 1:**
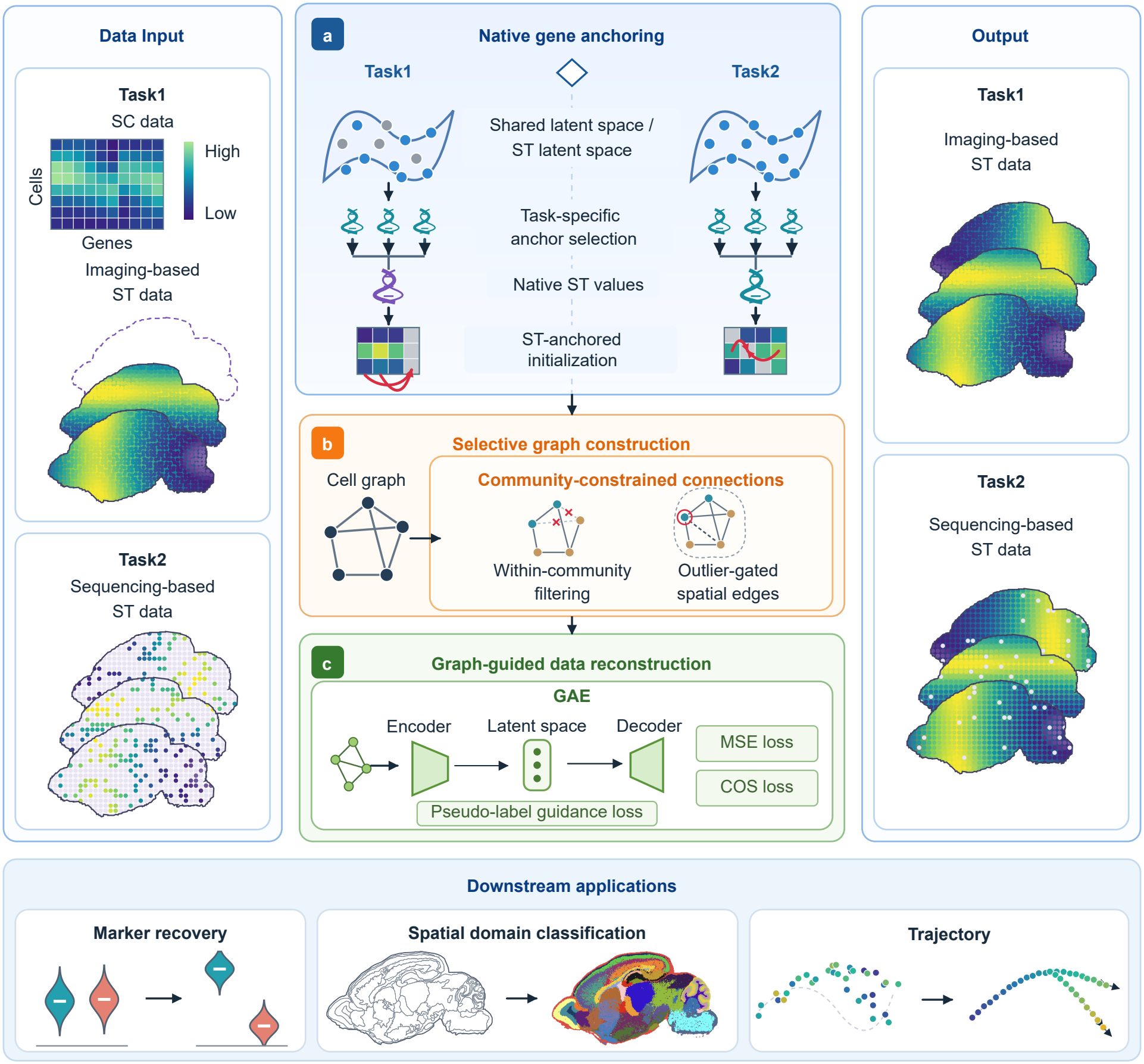
Overview of NEST. Inputs comprise ST expression and spatial locations; Task 1 additionally uses scRNA-seq with imaging-based ST for panel completion, whereas Task 2 performs reference-free zero-entry reconstruction using sequencing-based ST. (a) Task-specific native gene anchoring operates in a shared reference–ST latent space for Task 1 and an ST-derived latent space for Task 2. It selects measured anchors through reference-derived or ST-derived relationships and uses native ST profiles to initialize unmeasured genes or zero entries, respectively. (b) Selective graph construction retains within-community mutual-nearest-neighbor expression edges and adds spatial edges gated by local expression outliers. (c) Graph-guided reconstruction combines MSE and cosine reconstruction losses with pseudo-label guidance. The resulting profiles support downstream analyses such as marker recovery, spatial-domain classification, and trajectory inference.

### 2.2 Native Gene Anchoring

For panel completion, native gene anchoring separates reference-derived gene relationships from the expression values used to initialize predictions. An autoencoder trained on the shared ST genes [20] embeds ST locations and reference cells using *P*. Each location receives a mapped reference profile by inverse-distance weighting of nearby reference cells in this latent space [21]. These profiles serve as an intermediate representation for identifying gene relationships, rather than directly supplying the initialized spatial expression.

For each gene *g* ∈ *Q*, NEST compares its mapped expression profile with those of genes in *P* across spatial locations. The most similar genes, measured by cosine similarity, form an anchor set *A*_*g*_. Normalized similarities provide nonnegative weights α_*gj*_, with uniform weights used when their sum is numerically zero. The anchored matrix is constructed as

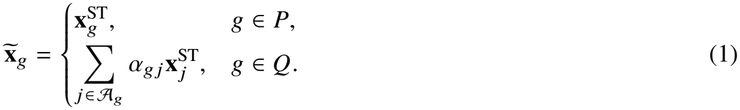

Thus, the reference determines the anchors and their relative contributions, while target-tissue measurements supply the expression values. This ties initialization to native expression patterns without directly transferring reference expression into the reconstructed panel. The anchored matrix contains the shared genes and remaining reference genes; final output is restricted to the requested targets. The autoencoder objective, reference mapping, and weight calculations are specified in Supplementary Methods.

For zero-entry reconstruction, all genes are measured. An autoencoder trained on the complete measured matrix provides decoded expression profiles for selecting each gene’s *k*_*g*_ most similar other measured genes by cosine similarity. Their nonnegative similarities are normalized as weights, with uniform weights if their sum is numerically zero. The weighted average of these neighbors’ original ST expression initializes only the target gene’s zero entries, retaining its nonzero measurements. This produces a reference-free anchored matrix for graph-guided reconstruction; the exact initialization rule is given in Supplementary Methods.

### 2.3 Community-Constrained Reconstruction

NEST separates the restriction of information exchange from the incorporation of spatial context: expression communities constrain which locations can exchange information, while local outlier detection determines where spatial connections are additionally introduced. This design limits mixing between distinct expression populations while avoiding the uniform application of spatial smoothing. Leiden communities [22] are inferred from the measured expression. In both tasks, expression-neighbor connections are retained only between mutual neighbors within the same community. Local outlier factor [23] is evaluated within each community using an anchored-expression representation in both tasks. Spatial connections are retained only when selected from an outlier to a neighbor in the same community. The reciprocal-neighbor requirement favors expression relationships supported from both endpoints, reducing one-sided connections that may arise from uneven local density. Restricting these relationships to the same Leiden community further limits propagation between distinct expression states. Spatial edges are added selectively rather than uniformly: only local expression outliers initiate connections to spatial neighbors within the same community, allowing spatial context to supplement locations whose expression neighborhoods may be less representative while avoiding cross-community smoothing. Exact representation construction, neighborhood definitions, and parameter settings are provided in Supplementary Methods and Supplementary Table S1.

Let 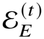 and 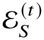 denote the retained directed expression and spatial edges for task *t*. The reconstruction graph is their symmetrized union:

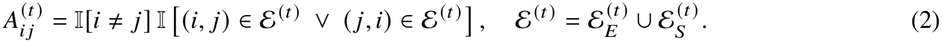

Community and outlier assignments are inferred from expression and do not constitute external cell-type labels or direct evidence of measurement error.

A graph autoencoder propagates the task-specific anchored matrix. Two graph-convolutional layers [24] with layer normalization are followed by a two-layer nonnegative decoder. Training combines expression reconstruction with an auxiliary classification objective:

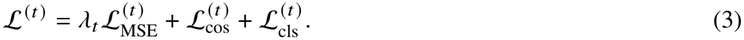

In both tasks, MSE and cosine disagreement are evaluated over the complete anchored matrix, with a sparsity-dependent weight *λ*_*t*_. MSE is averaged over all entries, and cosine disagreement is averaged over spatial locations. The matrix includes initialized unmeasured genes for panel completion and preimputed zero entries for zero-entry reconstruction. Initialized values serve as training targets rather than independent measurements.

The classification term is cross-entropy against pseudo-labels obtained by *k*-means clustering of measured-expression autoencoder embeddings, with the cluster number determined by Leiden. The zero-entry task trains its autoencoder on all entries of the measured matrix using weighted MSE and cosine disagreement, without reference data. This auxiliary objective encourages consistency with the preliminary expression partition. Full objectives, edge-selection rules, output rules, and implementation details are given in Supplementary Methods; task-specific parameter settings appear in Supplementary Table S1.

NEST is available at https://github.com/lty10086/NEST. The datasets and associated descriptions used in this study are available to reviewers through a private Zenodo preview record.

## 3 Results

### 3.1 Paired Xenium–Visium HD Measurements Validate Recovery of Missing Spatial Expression

We used paired Xenium and Visium HD measurements from the same FFPE human lung adenocarcinoma section to test whether NEST could recover spatial expression missing from either assay. Visium HD provided measurements of genes absent from the Xenium panel, whereas Xenium supplied an independent comparison for reconstructing undetected expression in Visium HD. Registered Xenium transcripts were aggregated into native 16-*µ*m Visium HD bins, enabling comparison at matched spatial locations.

For panel completion, NEST used Xenium-observed genes and an scRNA-seq reference to predict cluster-specific genes absent from the Xenium panel but measured by Visium HD. Gene-specific Otsu thresholds defined expression-enriched regions in the Visium HD measurements [25], and continuous predictions were evaluated by gene-wise AUC [26]. NEST achieved a median AUC of 0.801, compared with 0.748 for SpaIM and 0.728 for Tangram (Fig. 2a). Predicted *MYL9* expression reproduced a spatial distribution supported by Visium HD (Fig. 2c), with additional examples for *SCGB1A1, BTG1*, and *CXCR4* in Supplementary Fig. S1a. These results show that NEST extended the information available from the targeted Xenium panel by predicting expression patterns supported by an independent spatial assay. Shared-gene agreement provides context for assessing whether integration methods achieve basic agreement between platforms; because it concerns a different gene set, it is not a same-target baseline for panel completion.

**Fig 2:**
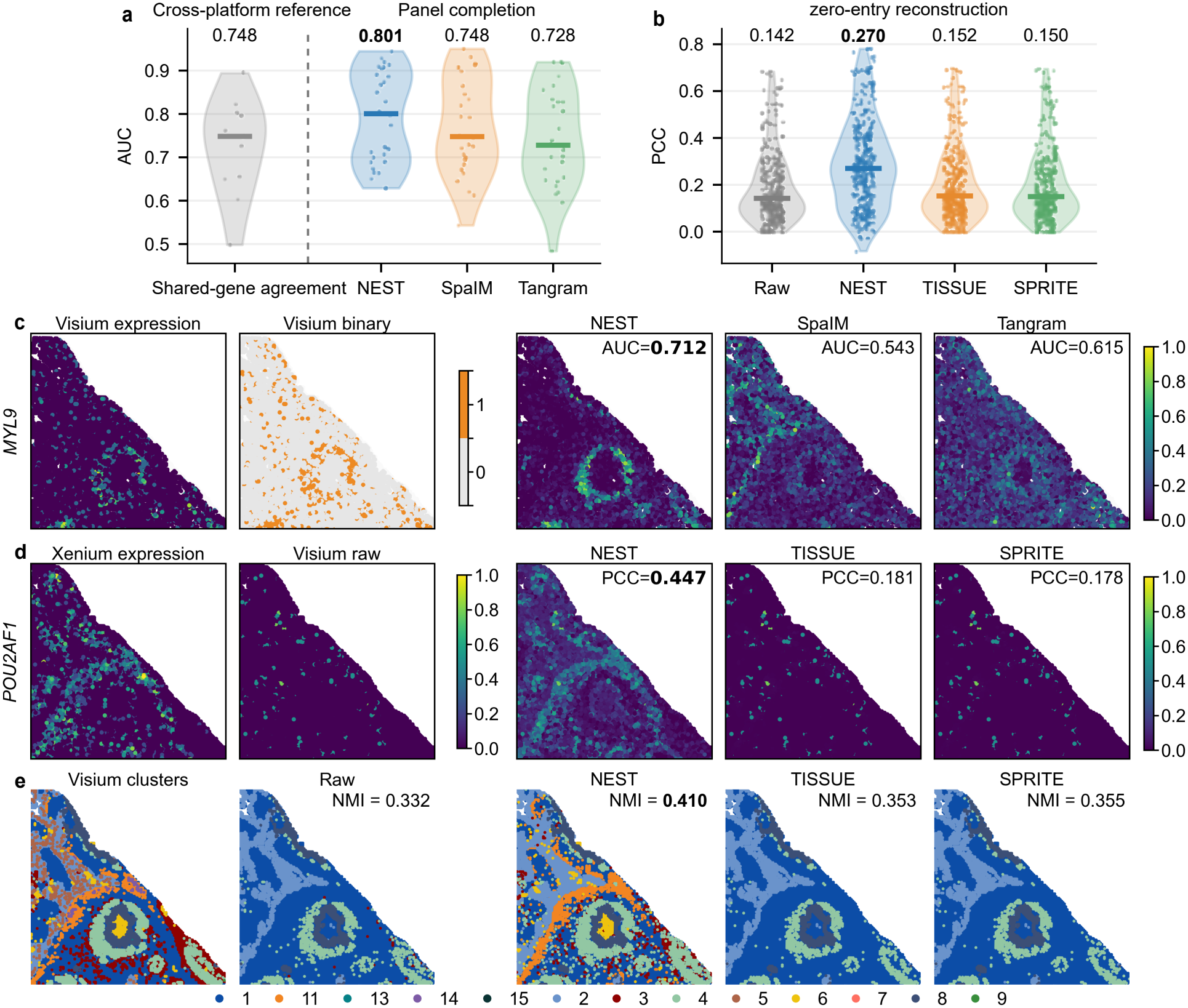
Cross-platform evaluation using paired Xenium and Visium HD measurements. (a) Cross-platform shared-gene agreement and gene-wise AUC for panel completion; shared-gene agreement is a reference on a different gene set. (b) Gene-wise PCC with Xenium across all matched bins for raw and reconstructed Visium profiles. Summary values in (a,b) are medians across genes. (c) Panel completion for *MYL9*. (d) Zero-entry reconstruction for *POU2AF1*; raw Visium shows observed sparsity. (e) Spatial clustering compared with official Visium labels; titles report NMI. Expression colors are scaled for display. Bold values indicate the best reported result.

For zero-entry reconstruction, NEST used only Visium HD expression and spatial coordinates, while retaining observed nonzero values; Xenium measurements were reserved for evaluation. For raw Visium and three reconstruction methods, PCC with Xenium was calculated per gene across all matched bins and summarized by the median across genes. The median PCC was 0.142 for raw Visium HD, 0.270 for NEST, 0.152 for TISSUE, and 0.150 for SPRITE (Fig. 2b). The *POU2AF1* maps illustrate the recovered spatial pattern (Fig. 2d), with additional examples for *MZB1, LGALS3BP*, and *FCGR3A* in Supplementary Fig. S1b. Raw Visium maps illustrate observed sparsity, but sparsity or nondetection alone does not establish that every zero is a technical dropout.

We next assessed whether recovering expression improved the resolution of tissue organization. Clustering mutual information (NMI) relative to the official Visium cluster labels aligned to the native 16-*µ*m bins increased from 0.332 for raw profiles to 0.410 after NEST reconstruction, compared with 0.353 for TISSUE and 0.355 for SPRITE (Fig. 2e). In particular, clusters 3, 6, and 11 were more accurately recovered by NEST than by raw data or the comparator reconstructions, as judged by their correspondence to the official cluster map. Together, the paired-assay comparison and improved clustering support the recovery of biologically informative expression from incomplete spatial measurements, extending gene coverage in Xenium and improving the utility of sparse Visium HD profiles.

### 3.2 NEST Achieves Consistent Performance Across Technologies and Masking Levels

We next evaluated NEST across 51 datasets, comprising 23 imaging-based datasets for panel completion and 28 sequencing-based datasets for zero-entry reconstruction. The imaging benchmarks included 15 datasets aggregated into rectangular spatial bins without cell segmentation and eight CosMx datasets aggregated by segmented cells. The latter provide cell-based expression profiles whose unit of observation more closely matches that of the scRNA-seq reference. Panel completion was evaluated using identical ten-fold gene splits across methods, whereas zero-entry reconstruction was assessed by masking observed nonzero entries. Panel-completion performance was measured using the Pearson correlation coefficient (PCC), Spearman rank correlation coefficient (SPCC), root mean squared error (RMSE), and Jensen–Shannon (JS) divergence [27]; zero-entry reconstruction was assessed using PCC, SPCC, and RMSE. Performance across imaging metrics was summarized by mean normalized ranks, with higher values indicating better performance. Detailed scoring and aggregation procedures are provided in Supplementary Methods.

Across the 15 spot-level imaging datasets, NEST achieved a mean normalized rank of 0.937 ± 0.117, compared with 0.869 ± 0.111 for SpaIM, and ranked first on 11 datasets (Fig. 3a). Its mean PCC was 0.332, compared with 0.322 for SpaIM. Across the eight cell-level CosMx datasets, NEST ranked first on all four metrics in every dataset, whereas the next-best method, gimVI, achieved a mean normalized rank of 0.828 ± 0.058 (Fig. 3b). NEST achieved a mean PCC of 0.217, compared with 0.187 for gimVI. Individual metric rankings are shown in Supplementary Fig. S2. The consistent rankings on cell-level datasets may partly reflect the closer correspondence between segmented-cell profiles and the scRNA-seq reference, although differences in platform, tissue, and gene-panel composition also distinguish the two benchmark groups.

**Fig 3:**
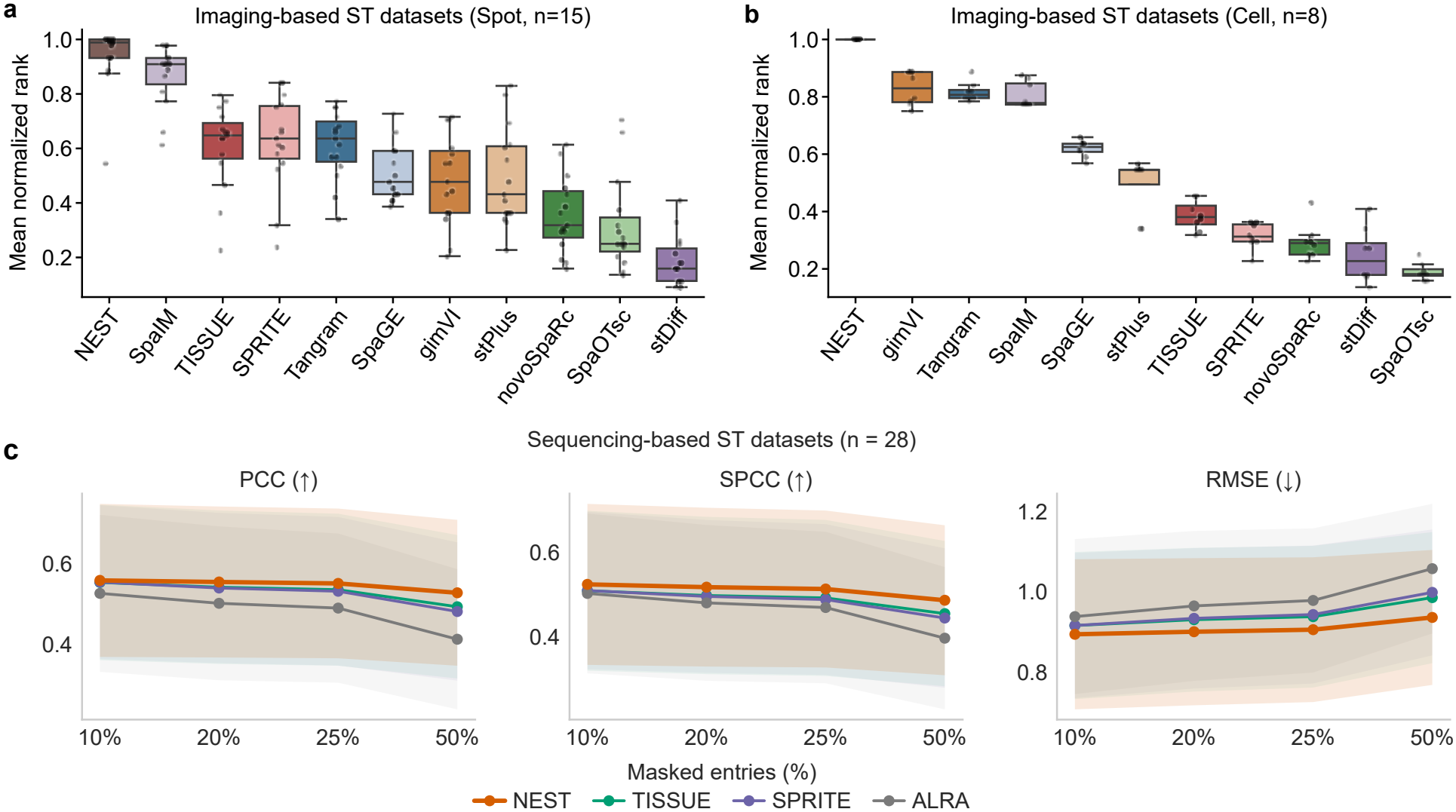
Performance across imaging- and sequencing-based ST datasets. (a,b) Mean normalized ranks across PCC, SPCC, RMSE, and JS divergence for 15 spot-level and eight cell-level imaging datasets. Higher ranks indicate better performance. Boxes show the interquartile range, central lines the medians, and points individual datasets. (c) Mean PCC, SPCC, and RMSE across 28 sequencing-based datasets at four masking levels; shaded bands show across-dataset standard deviations. Aggregate values are listed in Supplementary Tables S2–S5.

For the 28 sequencing-based datasets, we masked 10%, 20%, 25%, or 50% of observed nonzero entries and compared NEST with ALRA [28] and the evaluated TISSUE and SPRITE configurations. NEST achieved the highest mean PCC and SPCC and the lowest mean RMSE at every masking level (Fig. 3c). At 50% masking, its mean PCC was 0.528, compared with 0.493 for TISSUE, and its mean RMSE was 0.936, compared with 0.985. NEST retained comparatively stable performance at 50% masking, whereas the other methods showed more pronounced declines in correlation and increases in error. From 10% to 50% masking, mean PCC decreased from 0.559 to 0.528 for NEST, compared with 0.554 to 0.493 for TISSUE, 0.554 to 0.482 for SPRITE, and 0.527 to 0.413 for ALRA. Aggregate results are reported in Supplementary Tables S2–S5.

Together, these benchmarks demonstrate consistent performance in predicting held-out genes and reconstructing artificially masked expression across imaging- and sequencing-based datasets. The sequencing benchmarks specifically assess recovery of withheld nonzero measurements across increasing levels of artificial missingness, complementing the paired-assay evaluation of expression undetected in the original spatial measurements.

### 3.3 Reconstructed Expression Improves Cell-Type Clustering, Spatial-Domain Assignment, and Developmental Ordering

We next examined whether reconstruction improved biological analyses beyond held-out expression prediction. In STARmap mouse brain [6], reference scRNA-seq expression was log1p transformed and restricted to highly variable genes. Genes were ranked within each cell type using the Wilcoxon rank-sum test. At Top *n* (*n* = 1, … , 10), the top *n* genes per cell type were selected, genes already measured by STARmap were removed, and the remaining markers were combined across cell types. The same nested target sets were used for all methods; predicted markers were added cumulatively to the measured profiles, and clustering was evaluated against the STARmap cell-type annotations.

NEST was the only evaluated method to maintain clustering performance above the raw-data baseline throughout cumulative marker addition (Fig. 4a). At Top10, clustering NMI increased from 0.608 to 0.672, whereas all evaluated comparators finished below the raw-data baseline. Thus, extending the gene panel did not automatically improve cell-type clustering; the benefit depended on the reconstructed expression profiles. The corresponding embeddings illustrate the resulting cell-type organization (Supplementary Fig. S3a).

**Fig 4:**
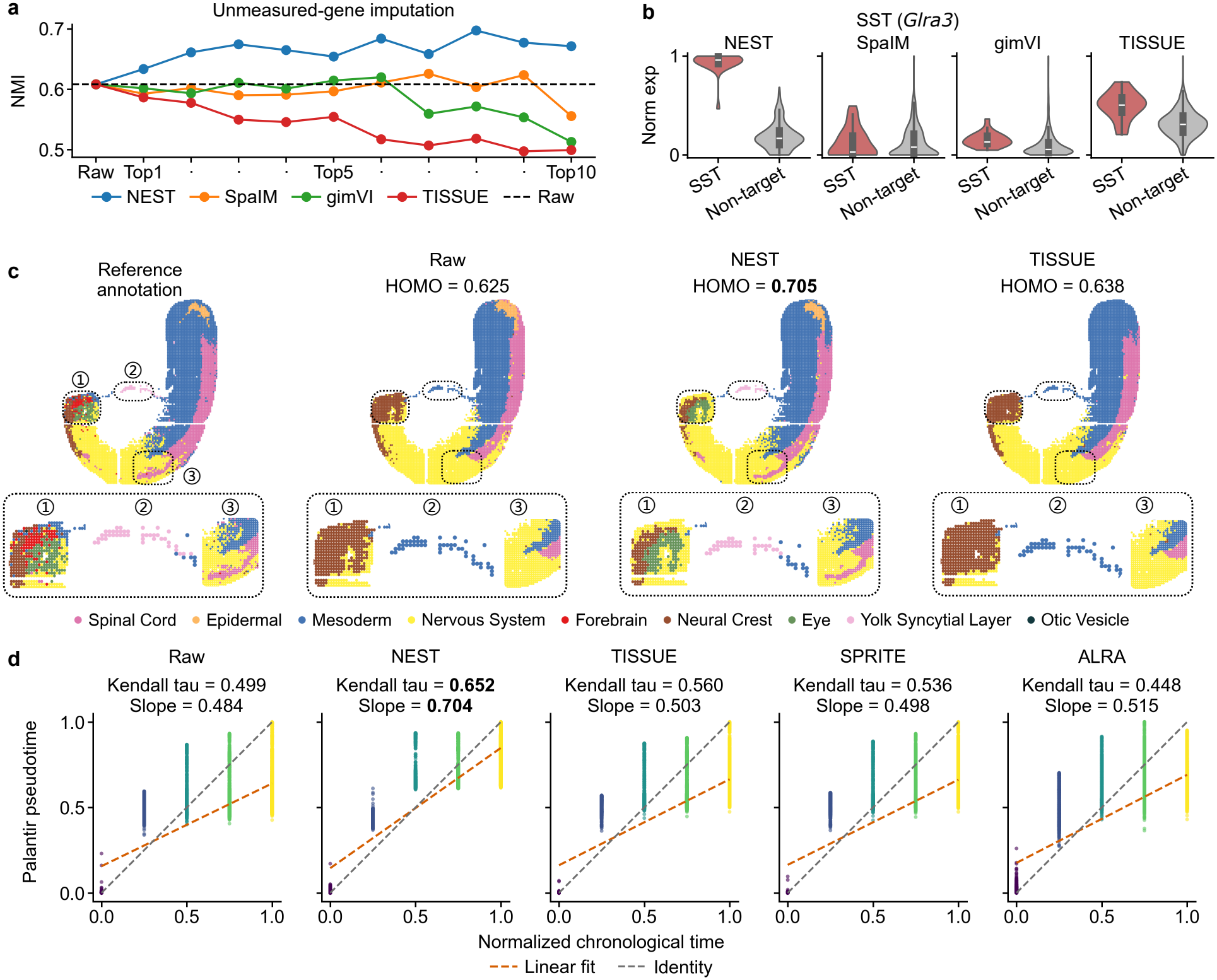
Downstream analyses using reconstructed expression. (a) STARmap clustering NMI after adding unmeasured markers selected from the top *n* reference genes per cell type (*n* = 1, … , 10); the raw-data baseline is 0.608. (b) Min–max-normalized predicted *Glra3* expression in SST and other cells. (c) ZESTA spatial-domain assignments at 24 h post fertilization; HOMO denotes homogeneity relative to layer_annotation. Enlargements show the Eye (①), Yolk Syncytial Layer (②), and Spinal Cord (③) regions. (d) Palantir pseudotime versus normalized stage order across five developmental stages; titles report Kendall’s *τ* and the fitted slope. Gray dashed lines show *y* = *x*, and orange dashed lines show the fitted linear trends.

We further examined whether predicted markers showed expression specificity consistent with the annotated cell types. For *Glra3*, an SST marker in this analysis, median normalized predicted expression was 0.959 in SST cells and 0.168 in the remaining cells (Fig. 4b). Expression was min–max scaled to [0, 1] across all cells separately for each gene and method. Additional examples for *Sox10, Myrf, Myh8*, and *Col24a1* showed enrichment in their corresponding annotated populations (Supplementary Fig. S4). These patterns support the biological consistency of the predicted markers, although their expression was not directly measured in the STARmap panel.

We then assessed whether zero-entry reconstruction improved spatial-domain assignment in the ZESTA zebrafish-embryo atlas [29]. The 24 hpf subset was restricted to highly variable genes, yielding 5,271 spatial bins and 5,383 genes; raw counts were taken from the counts layer, coordinates from spatial x and spatial y, and layer annotation supplied the HOMO reference labels. NEST increased homogeneity from 0.625 in raw data to 0.705, compared with 0.638 for TISSUE (Fig. 4c), 0.640 for SPRITE, and 0.489 for ALRA (Supplementary Fig. S5). The maps and enlarged views show assignments in the eye, yolk syncytial layer, and spinal cord regions. These results indicate improved agreement between expression-based spatial domains and annotated anatomy.

Finally, we tested developmental ordering at 3.3, 5.25, 10, 12, and 18 hpf. Restriction to highly variable genes yielded 7,895 spatial bins and 5,138 genes. Agreement between Palantir pseudotime [30] and stage order increased from Kendall’s *τ* = 0.499 in raw data to 0.652 after NEST reconstruction, compared with 0.448 for ALRA. The corresponding values were 0.536 for SPRITE and 0.560 for TISSUE (Fig. 4d). Kendall’s *τ* was used as the primary ordering statistic because it evaluates monotonic agreement without requiring a linear relationship between pseudotime and developmental stage; the fitted slopes in Fig. 4d are shown as descriptive summaries of the temporal trend.

Together, these analyses show that NEST reconstruction improved the utility of incomplete spatial profiles for cell-type clustering, anatomical-domain assignment, and developmental-stage ordering. Panel completion supplied informative markers beyond the measured gene panel, while zero-entry reconstruction improved the correspondence of sparse expression profiles with annotated spatial and temporal organization.

### 3.4 Component Contributions and Computational Efficiency

We assessed native gene anchoring and graph-guided reconstruction using identical ten-fold gene splits across variants on CosMx human lung-tumor and osmFISH data [31]. Variant definitions and joint UMAP construction are described in Supplementary Methods. On CosMx, native gene anchoring achieved a mean gene-wise PCC of 0.199, compared with 0.141 without anchoring and 0.177 with random anchors (Fig. 5a). The corresponding osmFISH values were 0.366, 0.230, and 0.200 (Supplementary Fig. S6a). The complete anchoring procedure therefore outperformed both alternatives in both datasets, supporting its contribution to held-out gene prediction. Native gene anchoring also positioned the reconstructed profiles closer to the observed ST data in the joint embeddings. On CosMx, the reconstructed-to-observed centroid distance was 9.93 with native gene anchoring, compared with 17.43 without anchoring and 14.47 with random anchors; on osmFISH, the corresponding distances were 4.47, 8.31, and 7.49 (Fig. 5b; Supplementary Fig. S6b). Because distances in a UMAP embedding depend on the learned representation, these results are treated as complementary descriptive evidence rather than a stand-alone measure of reconstruction accuracy.

**Fig 5:**
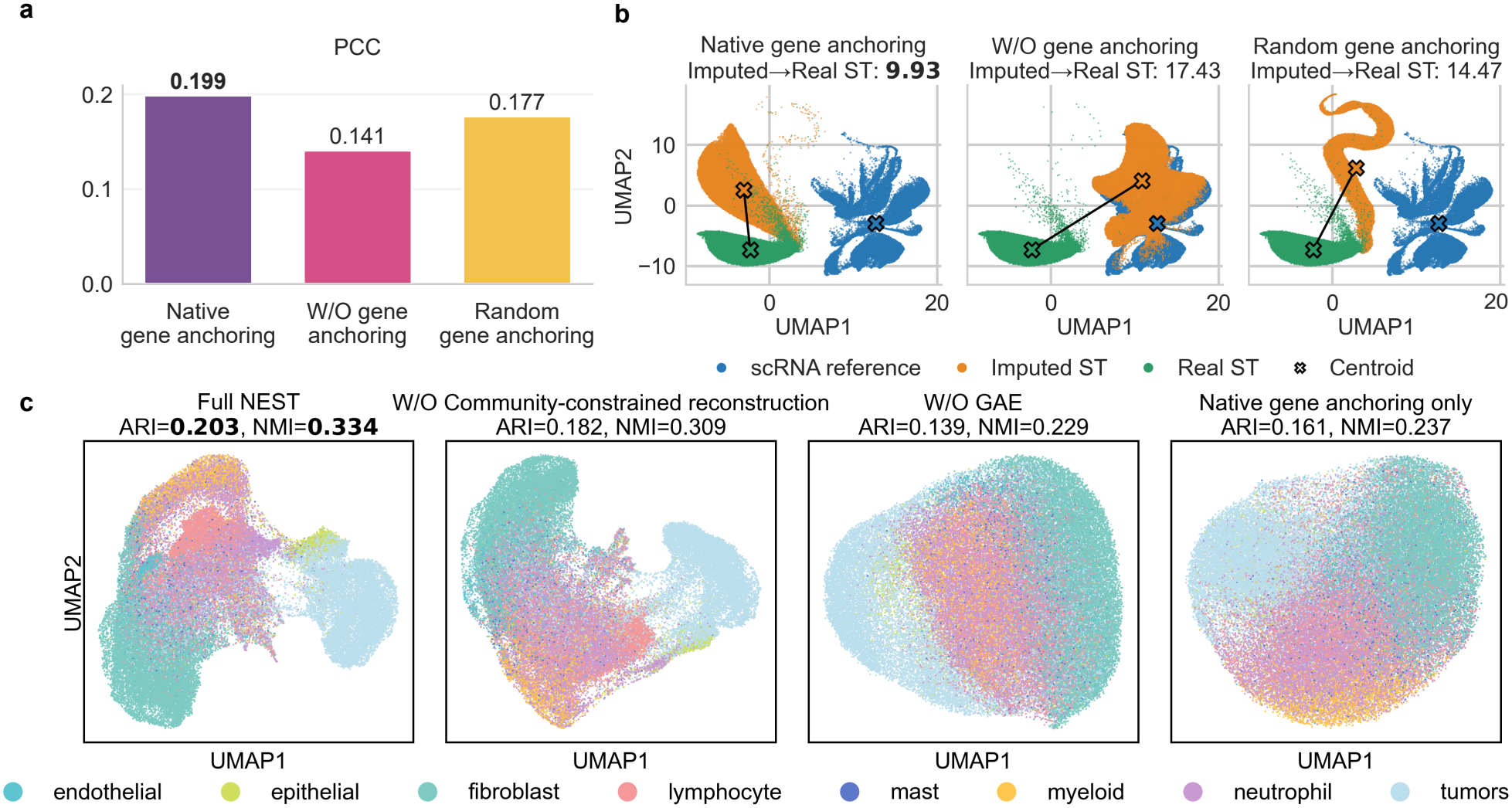
CosMx ablations. (a) Mean gene-wise PCC with native gene anchoring, without anchoring, and with random anchors. (b) Joint UMAPs of reference, observed ST, and reconstructed ST; values are Euclidean distances between reconstructed and observed centroids in the displayed embedding. (c) Cell-type UMAPs for full NEST, an unrestricted expression graph, a nongraph autoencoder, and native gene anchoring alone; titles report ARI and NMI.

We next compared full NEST with variants using an unrestricted expression graph, a nongraph autoencoder, or native gene anchoring alone. On CosMx, full NEST achieved an adjusted Rand index (ARI) of 0.203 and an NMI of 0.334. These values decreased to 0.182/0.309 without community-constrained reconstruction and 0.139/0.229 without GAE; anchoring alone yielded 0.161/0.237 (Fig. 5c). On osmFISH, full NEST achieved an ARI/NMI of 0.189/0.345, compared with 0.158/0.328 without community-constrained reconstruction, 0.059/0.161 without GAE, and 0.033/0.117 with anchoring alone (Supplementary Fig. S6c). Full NEST thus achieved the highest ARI and NMI among the evaluated variants in both datasets. The magnitude of the differences varied across datasets, indicating that the benefits of the components depended on the expression data and analysis setting. These ablations support native gene anchoring and graph-guided reconstruction, but do not separately isolate community constraints and outlier-initiated spatial connections.

Computational efficiency was evaluated using the first fold of ten-fold gene cross-validation on a MERFISH dataset containing 8,425 spots and 347 genes. The environment had two RTX 3080 GPUs, an Intel Xeon Platinum 8352C CPU (2.10 GHz, 12 vCPU), and 48 GB RAM, running Ubuntu 22.04 with Python 3.10, PyTorch 2.1.2, and CUDA 11.8. NEST required 1.5 min (Supplementary Fig. S7).

## 4 Discussion and Conclusion

NEST addresses two complementary limitations of spatial transcriptomics: genes absent from targeted panels and expression undetected in sparse measurements. Its central design separates the information used to establish gene relationships from the expression values used to initialize predictions. Reference-derived relationships identify measured gene anchors, while expression from the target tissue supplies the initial values for unmeasured genes. Community-constrained graph construction then controls information exchange, with spatial connections incorporated selectively from local expression outliers. Together, these components provide a framework for reference-guided panel completion and reference-free zero-entry reconstruction that grounds predictions in the available tissue measurements.

The results support the biological utility of reconstruction beyond agreement with artificially withheld expression. Paired Xenium–Visium HD measurements provided complementary evidence for predicting genes outside a targeted panel and recovering expression undetected by a sparse assay. In STARmap, adding predicted markers did not uniformly improve clustering across methods: NEST alone maintained performance above the raw-data baseline throughout the evaluated additions. This distinction suggests that extending gene coverage is useful when the added profiles preserve information relevant to cell identity, rather than simply increasing the number of features. Improvements in anatomical-domain assignment and developmental-stage ordering in zebrafish embryos further show how reconstruction can support analyses of spatial and temporal organization. These downstream results demonstrate utility and consistency with biological annotations, although they do not independently validate every reconstructed expression value.

The benefits of reconstruction depend on the information available in the measured panel, reference, and tissue representation. Native anchoring requires measured genes that are informative about the targets, while reference-derived relationships may be less reliable for cell states poorly represented in the reference. The unit of spatial observation may also influence this correspondence. Segmented-cell profiles more closely match the cellular units of an scRNA-seq reference than profiles aggregated over rectangular spatial bins, which may mix signals from multiple cells. This difference offers one possible explanation for the consistent relative performance observed across the cell-level CosMx datasets. However, platform, tissue, and gene-panel composition also differed between the benchmark groups, so the present comparison does not isolate the effect of cell segmentation. Likewise, variation in the effects of component ablations across CosMx and osmFISH indicates that the contributions of anchoring and graph-guided reconstruction depend on the dataset.

Taken together, the evaluation design connects expression-level recovery with biological utility: held-out and paired-assay comparisons quantify agreement with independently available expression, whereas clustering, spatial-domain assignment, and developmental ordering assess the relevance of the reconstructed profiles to downstream analysis. This combination provides a practical framework for evaluating reconstruction methods on datasets with different forms of available validation.

Several limitations remain. First, cell-graph construction and graph-autoencoder training can require substantial memory and computation on very large cell-resolution datasets, despite the memory-efficient implementation. Second, although the same rule-based parameter scheme was applied across datasets, platform-specific tuning may further improve performance for datasets with markedly different sparsity or spatial resolution. Third, broader validation using additional paired assays, tissues, and disease conditions would help establish the generalizability of NEST across emerging spatial transcriptomics technologies.

NEST provides a framework for extending gene coverage and reconstructing sparse expression while grounding predictions in measurements from the target tissue. Across the evaluated imaging- and sequencing-based datasets, the results support its utility for recovering biologically informative expression patterns and improving downstream analysis of incomplete spatial profiles.

