## Supplementary Material for "NEST: Spatial transcriptome reconstruction with native gene anchoring and selective graph learning"

This appendix provides implementation details and additional results supporting the main paper. Supplementary Methods describes numerical and computational conventions. Figures S1–S7 provide additional evaluations. Table S1 lists parameter settings; Tables S2–S5 provide recalculated means and sample standard deviations underlying the benchmark summaries.

### Supplementary Methods

The following sections specify the reconstruction objectives, parameter settings, and evaluation procedures. Table S1 summarizes task-specific settings; shared settings are described below the table. Code and dataset access links are provided in the main paper.

#### Inputs, target selection, and preprocessing

Let $\mathbf{X}^{\mathrm{ST}} \in \mathbb{R}_+^{n \times p}$ denote the measured expression of $p$ genes at $n$ spatial locations, and let $\mathbf{S} \in \mathbb{R}^{n \times d}$ contain their spatial coordinates. NEST addresses two complementary reconstruction tasks.

For panel completion, $P$ denotes the $p$ genes shared by ST and the reference and used for training. A reference matrix $\mathbf{X}^{\mathrm{SC}} \in \mathbb{R}_+^{m \times (p+q)}$ provides expression profiles for $m$ scRNA-seq cells over $P$ and the remaining reference genes $Q$. The internal anchored matrix covers all genes in $P \cup Q$, while predictions are returned for a requested target set $Q_{\mathrm{target}} \subseteq Q$. By default, the targets are all reference genes absent from ST. In gene-wise validation, held-out targets are excluded from $P$ before representation learning, reference mapping, and anchor selection. Original ST genes outside the modeled reference set are retained in the output.

For zero-entry reconstruction, $\mathbf{X}^{\mathrm{ST}}$ contains the measured genes supplied to the model. NEST uses only this matrix and $\mathbf{S}$, without a reference transcriptome. By default, it reconstructs all zero-valued entries, $\Omega_0 = \{(i, j) : X_{ij}^{\mathrm{ST}} = 0\}$, while retaining observed nonzero values. This task does not assume that every observed zero represents technical nondetection.

The implementation does not automatically normalize or log-transform expression inputs. ST and reference profiles for panel completion must be supplied on a consistent nonnegative scale. Zero-entry reconstruction applies gene-wise scaling with `max_value=10` to separate copies of the measured and preimputed matrices for representation construction; this scaling does not alter the reconstruction targets. Panel completion requires two-dimensional spatial coordinates. Both tasks use supplied coordinate distances without automatic axis standardization.

By default, zero-entry reconstruction replaces all input zeros and retains nonzero measurements. The public interface additionally accepts a user-specified replacement mask, which is not restricted by the interface to zero-valued entries. Setting `fill_zeros_only=False` without a replacement mask returns predictions at all entries. These optional output modes are distinct from the default zero-entry task described in the main text.

#### Numerical conventions

The cosine operation in the reconstruction losses is

$$C_{\varepsilon}(\mathbf{u}, \mathbf{v}) = \frac{\mathbf{u}^{\top}\mathbf{v}}{\max(\|\mathbf{u}\|_2, \varepsilon)\max(\|\mathbf{v}\|_2, \varepsilon)}, \qquad \varepsilon = 10^{-8}.$$

Reference mapping uses $\varepsilon = 10^{-8}$ in the inverse-distance weights; the configured mapping-neighbor count must not exceed the available reference cells. Panel-completion anchor weights are normalized by their sum, with uniform weights when the sum is zero. The panel-completion anchor count is capped by the number of shared training genes.

For zero-entry reconstruction, gene-neighbor similarities are obtained as one minus the cosine distance between decoded gene profiles and clipped below at zero. Their weights are normalized unless the sum is at most $10^{-12}$, in which case uniform weights are used. Self-genes are excluded, and the neighbor count is capped at $p - 1$. Both the autoencoder and graph-autoencoder expression losses use complete, unmasked vectors, with MSE averaged over all matrix entries and cosine disagreement averaged over all locations.

### Native gene anchoring: mapping and initialization

Native gene anchoring separates the information used to identify predictive gene relationships from the expression values used to initialize predictions. For panel completion, mapped reference profiles identify measured anchors for unmeasured genes. For zero-entry reconstruction, decoded measured-gene profiles identify other measured genes used to initialize zeros. In both tasks, native ST measurements supply the values combined into each initial prediction. The reference-mapping steps below apply only to panel completion.

**Reference-profile mapping.** An autoencoder $D_\phi(E_\theta(\cdot))$ is trained on the shared training genes. Writing its reconstruction as $\widehat{\mathbf{X}}_P = D_\phi(E_\theta(\mathbf{X}^{\mathrm{ST}}))$, the training objective is

$$\mathcal{L}_{\mathrm{AE}} = \frac{\lambda_{\mathrm{mse}}}{np} \left\| \widehat{\mathbf{X}}_P - \mathbf{X}^{\mathrm{ST}} \right\|_F^2 + \frac{1}{n} \sum_{i=1}^{n} \left( 1 - C_\varepsilon(\widehat{\mathbf{x}}_{iP}, \mathbf{x}_i^{\mathrm{ST}}) \right). \tag{S1}$$

Here, $\theta$ and $\phi$ are the encoder and decoder parameters, $C_\varepsilon$ denotes the stabilized cosine similarity defined above, and $\lambda_{\mathrm{mse}}$ balances squared reconstruction error against cosine disagreement. Its sparsity-dependent values are listed in Supplementary Table S1.

The trained encoder embeds both ST locations and reference cells using their expression on the shared gene set $P$. For each ST location $i$, let $\mathcal{R}_{k_{\mathrm{map}}}(i)$ denote its $k_{\mathrm{map}}$ nearest reference cells in this latent space, and let $d_{ir}$ denote the Euclidean distance to reference cell $r$. A mapped reference profile over $P \cup Q$ is constructed as

$$\mathbf{x}_i^{\mathrm{map}} = \sum_{r \in \mathcal{R}_{k_{\mathrm{map}}}(i)} w_{ir} \mathbf{x}_r^{\mathrm{SC}}, \qquad w_{ir} = \frac{(d_{ir} + \varepsilon)^{-1}}{\sum_{u \in \mathcal{R}_{k_{\mathrm{map}}}(i)} (d_{iu} + \varepsilon)^{-1}}. \tag{S2}$$

Here, $\varepsilon > 0$ stabilizes inverse-distance weights. These mapped profiles provide an intermediate representation for identifying gene relationships; they are not used directly as the initialized expression of unmeasured genes.

**Anchor selection.** For each unmeasured gene $g \in Q$, NEST computes its cosine similarity to every measured gene $j \in P$ using their mapped expression profiles across the $n$ spatial locations:

$$s_{gj} = \cos(\mathbf{x}_g^{\mathrm{map}}, \mathbf{x}_j^{\mathrm{map}}).$$

Here, $\mathbf{x}_g^{\mathrm{map}}$ denotes the column of the mapped matrix corresponding to gene $g$. The anchor set $\mathcal{A}_g$ comprises the $\min(K_{\mathrm{anchor}}, p)$ shared training genes with the largest similarity scores. Similarities are nonnegative for the nonnegative expression inputs. Let $S_g = \sum_{\ell \in \mathcal{A}_g} s_{g\ell}$. The weights are

$$\alpha_{gj} = \begin{cases} 1/|\mathcal{A}_g|, & S_g = 0, \\ s_{gj}/S_g, & \text{otherwise.} \end{cases}$$

**Initialization from native expression.** NEST applies these weights to the anchors’ measured ST profiles to construct the anchored expression matrix $\widetilde{\mathbf{X}} \in \mathbb{R}_+^{n \times (p+q)}$:

$$\widetilde{\mathbf{x}}_g = \begin{cases} \mathbf{x}_g^{\mathrm{ST}}, & g \in P, \\ \displaystyle\sum_{j \in \mathcal{A}_g} \alpha_{gj} \mathbf{x}_j^{\mathrm{ST}}, & g \in Q. \end{cases} \tag{S3}$$

Thus, the reference determines the anchors and their relative contributions, while native ST measurements supply the expression values used for initialization. The resulting matrix retains measured gene profiles and initializes unmeasured genes from patterns observed in the target tissue. It is subsequently used for selective graph construction and graph-guided reconstruction.

**Reference-free anchoring for zero-entry reconstruction.** An autoencoder is trained on all entries of the measured matrix using Eq. (S1), with $p$ equal to the number of supplied measured genes and the zero-entry parameter settings in Table S1. Let $\widehat{\mathbf{X}}^{\mathrm{AE}} = D_\phi(E_\theta(\mathbf{X}^{\mathrm{ST}}))$ denote its decoded expression. For each measured gene $g$, the set $\mathcal{A}_g^{\mathrm{zero}}$ comprises the $\min(k_g, p - 1)$ other measured genes with the smallest cosine distances to its decoded profile across locations. Define

$$s_{gj}^{\mathrm{zero}} = \max\left(0, 1 - d_{\cos}(\widehat{\mathbf{x}}_g^{\mathrm{AE}}, \widehat{\mathbf{x}}_j^{\mathrm{AE}})\right), \qquad S_g^{\mathrm{zero}} = \sum_{j \in \mathcal{A}_g^{\mathrm{zero}}} s_{gj}^{\mathrm{zero}}.$$

The weights are $\beta_{gj} = s_{gj}^{\text{zero}}/S_g^{\text{zero}}$ when $S_g^{\text{zero}} > 10^{-12}$ and $\beta_{gj} = 1/|\mathcal{A}_g^{\text{zero}}|$ otherwise. These weights are applied to the original measured expression, rather than decoded or previously preimputed values:

$$\widetilde{X}_{ig} = \begin{cases} X_{ig}^{\text{ST}}, & X_{ig}^{\text{ST}} > 0, \\ \displaystyle\sum_{j \in \mathcal{A}_g^{\text{zero}}} \beta_{gj} X_{ij}^{\text{ST}}, & X_{ig}^{\text{ST}} = 0. \end{cases} \tag{S4}$$

The resulting $n \times p$ anchored matrix retains all nonzero measurements and supplies the graph-autoencoder input and expression targets. The autoencoder embeddings retained for pseudo-label generation are those learned from the original measured matrix.

### Expression representations and graph construction

NEST constructs a community-constrained graph with outlier-initiated spatial connections. Expression edges are retained within inferred communities, and spatial edges are added selectively from local expression outliers to neighbors in the same community.

**Expression representations and communities.** For panel completion, PCA and a PCA-based neighborhood graph are computed from the shared measured expression, and Leiden community detection provides assignments $c_i$. UMAP coordinates from this neighborhood graph are used for expression-neighbor queries. For zero-entry reconstruction, the same sequence is applied to a copy of the original measured matrix after gene-wise scaling; scaling affects only this representation copy. Thus, community detection uses the PCA neighborhood graph, whereas expression-neighbor queries use the resulting UMAP representation.

**Mutual expression connections.** Let $\mathcal{N}^E(i)$ denote the expression neighbors returned by a KNN query at location $i$, after removing $i$ itself. In both tasks, expression edges require reciprocal neighbor membership within the same community:

$$\mathcal{E}_E^t = \{(i, j) : j \in \mathcal{N}^E(i),\ i \in \mathcal{N}^E(j),\ c_i = c_j\}, \quad t \in \{\text{panel}, \text{zero}\}.$$

One-way expression-neighbor relations are discarded in both tasks.

**Outlier-initiated spatial connections.** Local outlier factor is evaluated separately within each measured-expression community. In both tasks, LOF uses UMAP coordinates obtained by separately applying PCA, neighborhood construction, and UMAP to the task-specific anchored matrix; the community membership used to group locations remains the measured-expression assignment. For zero-entry reconstruction, the anchored matrix is the zero-preimputed matrix in Eq. (S4), and gene-wise scaling is applied to its representation copy before PCA. Let $o_i = 1$ indicate a detected outlier. The shared LOF neighborhood rule and minimum community size are reported below Supplementary Table S1.

Let $\mathcal{N}^S(i)$ denote the spatial neighbors obtained from coordinates $\mathbf{S}$ after removing the query location. Only spatial relations originating from outliers are retained:

$$\mathcal{E}_S = \{(i, j) : o_i = 1,\ j \in \mathcal{N}^S(i),\ c_i = c_j\}.$$

Both tasks retain spatial edges only when selected from an outlier within the same measured-expression community.

**Combined reconstruction graph.** For task $t \in \{\text{panel}, \text{zero}\}$, the retained edge sets are combined and symmetrized:

$$A_{ij}^{\text{con},t} = \mathbb{I}[i \neq j]\, \mathbb{I}\left[(i, j) \in \mathcal{E}_E^t \cup \mathcal{E}_S \ \vee\ (j, i) \in \mathcal{E}_E^t \cup \mathcal{E}_S\right]. \tag{S5}$$

Symmetrization makes retained edges undirected without enlarging the set of spatial relations selected from outliers. We omit the task superscript below. Community assignments and outlier flags are inferred from expression representations rather than external cell-type annotations; an outlier flag does not by itself establish measurement error.

The configured KNN query count includes the query location before self-neighbors are removed, so it is not the number of retained non-self neighbors. Further filtering by mutual membership and community can reduce this number. Counts are capped according to the rules in Table S1. Spatial relations are retained only when queried from a detected outlier; computing additional queries for nonoutliers does not change this selection rule.

### Graph-guided reconstruction: full objectives and outputs

NEST reconstructs expression by propagating the task-specific anchored matrix $\mathbf{Z} = \widetilde{\mathbf{X}}$ over the community-constrained graph. Its width is $p + q$ for panel completion and $p$ for zero-entry reconstruction. Both tasks share the graph-based architecture and use all entries for expression supervision, but differ in initialization and in the predictions retained in the final output.

**Shared reconstruction network.** Self-loops are added to the consensus graph before propagation. Two graph-convolutional layers are each followed by layer normalization. A two-layer decoder produces nonnegative expression:

$$
\begin{aligned}
\mathbf{H}^{(1)} &= \mathrm{LN}_1(\mathrm{GCN}_1(\mathbf{Z}, A^{\mathrm{con}})), \\
\mathbf{H}^{(2)} &= \mathrm{LN}_2(\mathrm{GCN}_2(\mathbf{H}^{(1)}, A^{\mathrm{con}})), \\
\mathbf{U} &= \mathrm{ReLU}(\mathbf{H}^{(2)}\mathbf{W}^{(d1)} + \mathbf{b}^{(d1)}), \\
\widehat{\mathbf{X}} &= \mathrm{ReLU}(\mathbf{U}\mathbf{W}^{(d2)} + \mathbf{b}^{(d2)}).
\end{aligned}
\tag{S6}
$$

Here, LN denotes layer normalization. Graph propagation remains within inferred expression communities.

The zero-entry autoencoder is trained on the original measured matrix using full-matrix weighted MSE and unmasked cosine disagreement, without the classification term. Its decoded profiles support native gene anchoring, while its latent representation supplies the embeddings needed for pseudo-label generation. The graph autoencoder is subsequently trained on the preimputed anchored matrix.

An auxiliary classification head predicts class probabilities $\mathbf{P}_i$ from $\mathbf{H}_i^{(2)}$. Its pseudo-labels $y_i^{\mathrm{AE}}$ are obtained by $k$-means clustering of the autoencoder embeddings, with the number of clusters determined by the preliminary Leiden partition. The corresponding loss is

$$
\mathcal{L}_{\mathrm{cls}} = \frac{1}{n} \sum_{i=1}^{n} \mathrm{CE}\left(\mathbf{P}_i, y_i^{\mathrm{AE}}\right).
$$

This term encourages consistency with the preliminary expression-based partition without requiring external cell-type annotations.

**Panel-completion objective.** For panel completion, the anchored matrix provides the expression reconstruction targets. Training combines squared error, cosine disagreement, and pseudo-label guidance:

$$
\begin{aligned}
\mathcal{L}_{\mathrm{panel}} = {} & \frac{\lambda_{\mathrm{mse}}}{n(p+q)} \left\| \widehat{\mathbf{X}} - \widetilde{\mathbf{X}} \right\|_F^2 \\
& + \frac{1}{n} \sum_{i=1}^{n} \left(1 - C_{\varepsilon}(\widehat{\mathbf{x}}_i, \widetilde{\mathbf{x}}_i)\right) + \mathcal{L}_{\mathrm{cls}}.
\end{aligned}
\tag{S7}
$$

The expression losses are evaluated over all measured and initialized genes. Thus, the model reconstructs the anchored profiles using the constrained graph; the initialized values of unmeasured genes serve as training targets rather than independent observations.

**Zero-entry reconstruction objective.** For zero-entry reconstruction, expression supervision covers all entries of the $n \times p$ anchored matrix, including values preimputed at original zeros. The objective is

$$
\begin{aligned}
\mathcal{L}_{\mathrm{zero}} = {} & \frac{\lambda_{\mathrm{mse}}}{np} \left\| \widehat{\mathbf{X}} - \widetilde{\mathbf{X}} \right\|_F^2 \\
& + \frac{1}{n} \sum_{i=1}^{n} \left(1 - C_{\varepsilon}(\widehat{\mathbf{x}}_i, \widetilde{\mathbf{x}}_i)\right) + \mathcal{L}_{\mathrm{cls}}.
\end{aligned}
\tag{S8}
$$

MSE is normalized by all $np$ entries, and cosine disagreement is averaged over the $n$ complete expression vectors. The sparsity-dependent coefficient $\lambda_{\mathrm{mse}}$ is listed in Table S1 and is also used for autoencoder training. Thus, both tasks use full-matrix expression supervision, with task-specific initialization and parameter schedules. Preimputed values are training targets rather than independently observed expression; the pseudo-label loss remains unchanged.

**Task-specific outputs.** After training, panel completion returns predictions for the requested targets and retains all other original ST entries:

$$
\mathbf{x}_g^{\mathrm{out}} =
\begin{cases}
\widehat{\mathbf{x}}_g, & g \in Q_{\mathrm{target}}, \\
\mathbf{x}_g^{\mathrm{ST}}, & g \text{ is an original ST gene outside } Q_{\mathrm{target}}.
\end{cases}
$$

Zero-entry reconstruction replaces only entries in the designated set $\Omega_0$:

$$
X_{ij}^{\mathrm{out}} =
\begin{cases}
\widehat{X}_{ij}, & (i,j) \in \Omega_0, \\
X_{ij}^{\mathrm{ST}}, & (i,j) \notin \Omega_0.
\end{cases}
$$

These rules preserve original ST values outside the requested panel-completion targets and retain observed nonzero values in the default zero-entry task. In gene-wise validation, held-out measured targets are replaced by predictions.

### Network architecture and training configuration

The autoencoder encoder contains two linear layers, each followed by layer normalization, without intervening ReLU activations. Its decoder contains two linear layers, each followed by ReLU. The graph autoencoder uses two `GCNConv` layers, each followed by layer normalization; there is no ReLU between the GCN layers. Self-loops are added before graph convolution, which uses the layer’s default normalization. Its decoder likewise contains two linear layers with ReLU after each, and a separate linear head produces classification logits. For input width $D$, both tasks use intermediate encoder and decoder widths of $\lfloor D/2 \rfloor$. Latent widths are given in Table S1; input widths can differ between the AE and GAE.

Memory-efficient computation uses checkpointing and feature decomposition during training; zero-entry prediction additionally uses 512-gene output chunks. These operations change computation and storage while preserving the objective. Task-specific parameters are summarized in Table S1.

### Benchmark scoring and aggregation

**Panel-completion evaluation.** All methods used identical ten-fold gene splits. Held-out predictions from all ten folds were concatenated into a complete prediction matrix. PCC, SPCC, RMSE, and JS divergence were calculated per gene and averaged across genes. Within each dataset, methods were ranked separately for each metric: higher PCC/SPCC and lower RMSE/JS received larger ranks. Ties received average ranks, each rank was divided by the number of methods, and the four normalized ranks were averaged with equal weight. Group summaries weight datasets equally. Rankings use the available three-decimal dataset-level values, with ties at that precision retained.

**Zero-entry reconstruction evaluation.** For each of the 28 sequencing-based datasets, 10%, 20%, 25%, or 50% of observed nonzero entries were masked. PCC, SPCC, and RMSE were summarized across datasets with equal weight. Higher PCC and SPCC and lower RMSE indicate better performance. Any dataset-level rank aggregation uses these three metrics with equal weight across metrics and masking levels; tied wins are shared equally.

**Dispersion.** Tables S2–S5 report sample standard deviations across datasets using the $n - 1$ denominator. These summaries describe dataset heterogeneity rather than seed variation or confidence intervals. Masking experiments evaluate recovery of artificially withheld nonzero values and do not establish whether an original zero reflects technical nondetection or biological absence.

### Paired-assay evaluation

Xenium transcripts passing the quality filter (QV $\geq$ 20) were registered and aggregated into native 16-$\mu$m Visium bins. For panel completion, gene-wise AUC compared continuous predictions with gene-specific Otsu labels derived from Visium HD; shared-gene agreement used a different gene set and was displayed only as a platform reference. For raw Visium and all reconstruction methods, PCC with Xenium was calculated per gene across all matched bins and summarized by the median across genes. NMI used the official Visium cluster labels aligned to the native 16-$\mu$m bins.

### Ablation variants and joint UMAP

Full NEST combines native gene anchoring, a community-constrained graph with selective spatial connections, and graph-autoencoder reconstruction. In the anchoring comparison, the no-anchoring variant returns directly mapped reference predictions, whereas random anchoring replaces similarity-selected anchors with randomly sampled measured genes, retaining the anchor count and using the selected genes’ similarity weights; PCC is evaluated after initialization, before graph reconstruction. In the reconstruction comparison, the no-consensus-graph variant replaces NEST’s graph with an unrestricted expression-KNN graph, the no-GAE variant replaces graph reconstruction with a nongraph autoencoder, and anchoring alone returns initialized expression without further fitting. All variants use the same ten-fold gene splits. Joint UMAP combines log1p expression over common genes from sampled reference cells, observed ST, and reconstructed profiles in one shared embedding; reconstructed-to-observed distances are Euclidean distances between the groups’ mean two-dimensional UMAP coordinates.

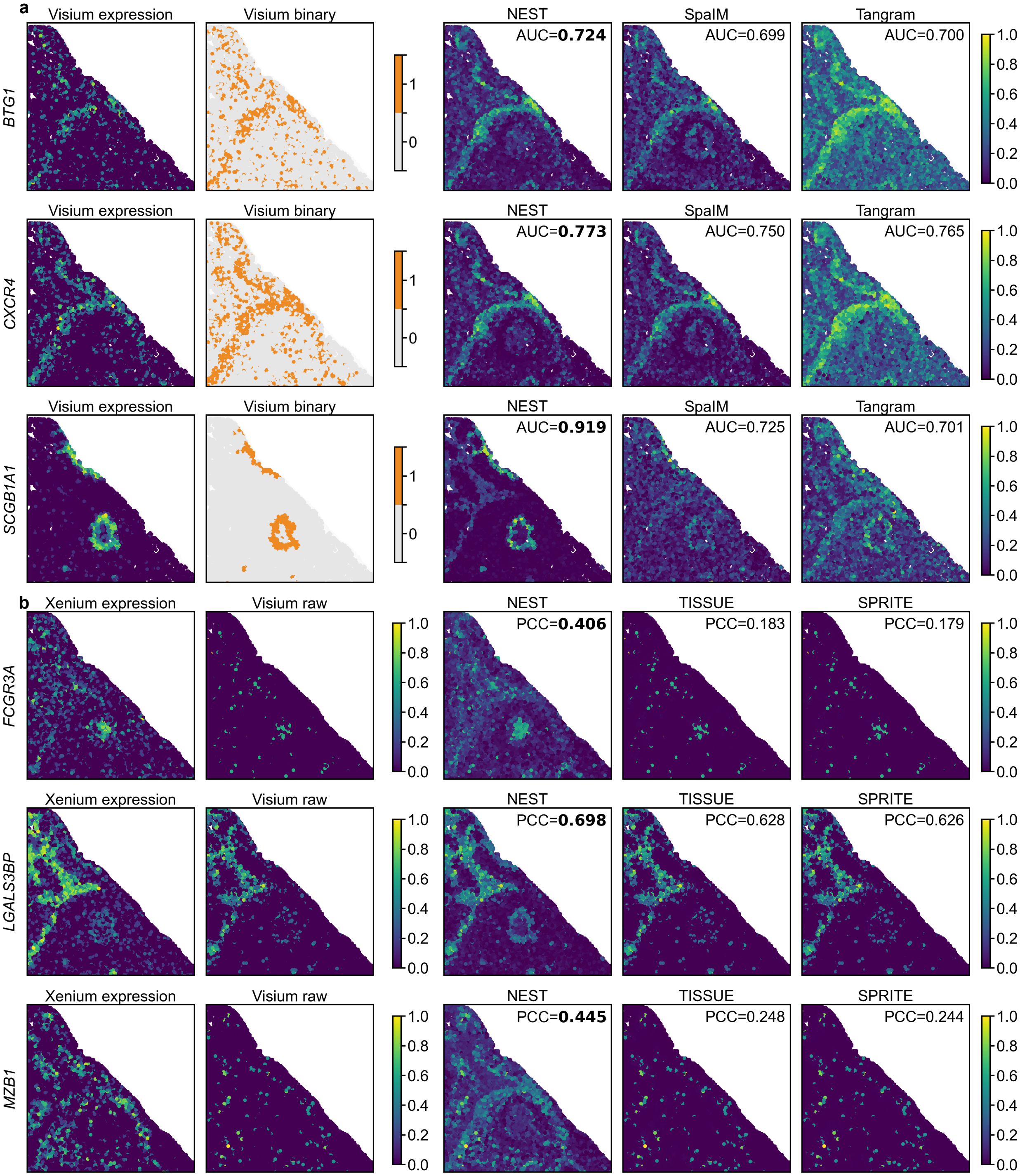


**Supplementary Fig. S1:** Additional paired Xenium–Visium HD examples. (a) Completion of *BTG1*, *CXCR4*, and *SCGB1A1*; columns show Visium expression, Otsu labels, and reconstructed maps, with gene-wise AUC. (b) Zero-entry reconstruction for *FCGR3A*, *LGALS3BP*, and *MZB1*; columns show Xenium, raw Visium, and reconstructed expression. PCC is calculated against log1p Xenium expression across all matched bins, as in main Fig. 2b. Raw maps illustrate sparsity, and display colors are scaled to $[0, 1]$. Bold values indicate the best result.

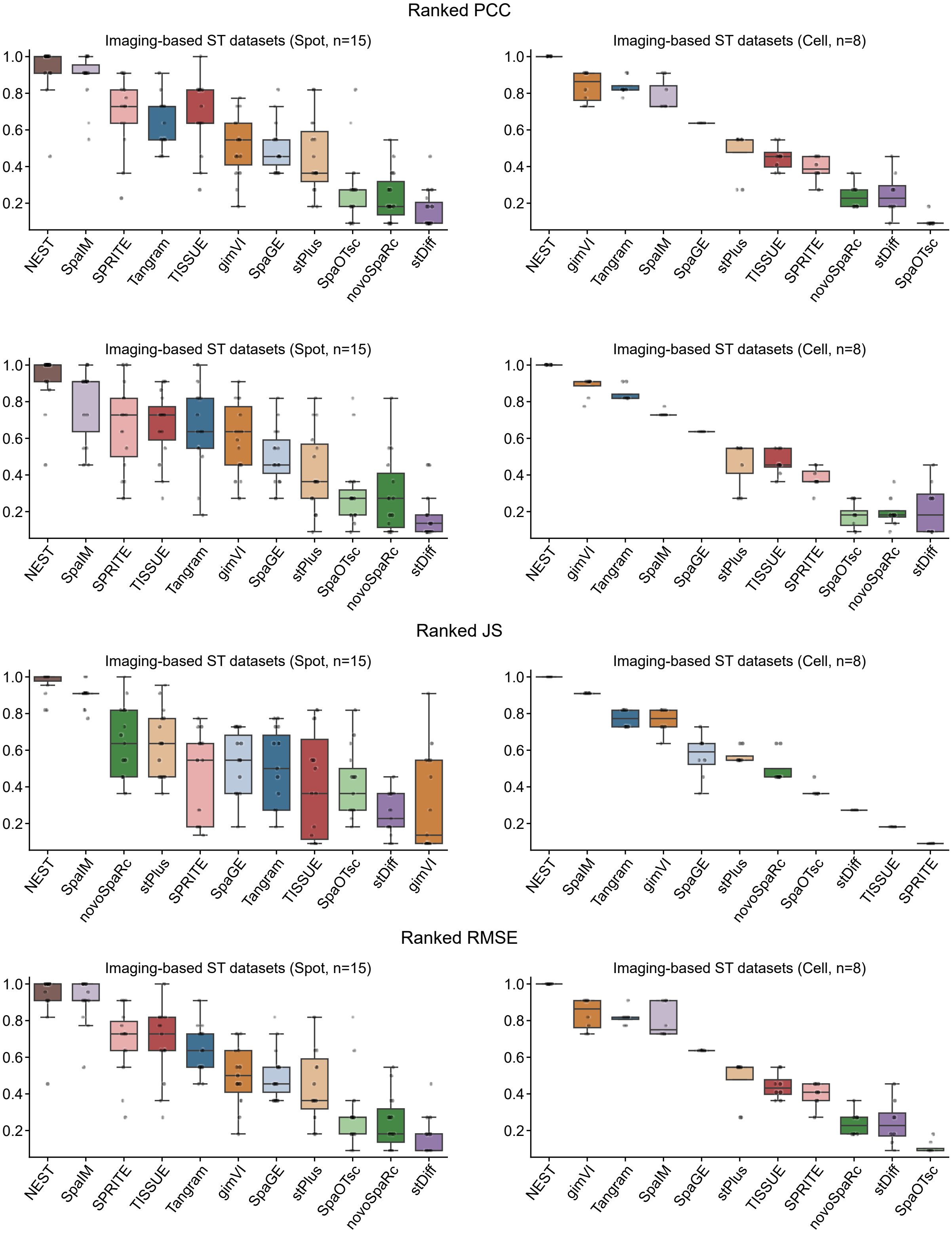


**Supplementary Fig. S2:** Per-metric rankings in ten-fold imaging-based ST cross-validation. The left column shows spot-level datasets ($n = 15$), and the right column shows cell-level datasets ($n = 8$); rows report PCC, SPCC, JS divergence, and RMSE. Boxes show interquartile ranges and central lines the medians; points represent individual datasets. Larger normalized ranks indicate better performance, including for RMSE and JS. Ranks use three-decimal metric values with average ranks for ties.

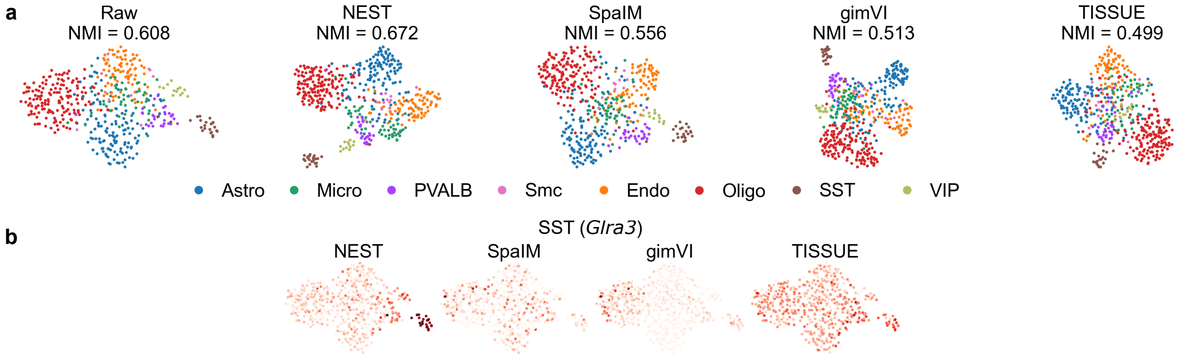


**Supplementary Fig. S3:** STARmap embeddings and marker projections accompanying main Fig. 4. (a) Cell-type UMAPs for raw data and completed profiles; titles report clustering NMI at Top10. (b) Predicted *Glra3* expression for NEST, SpaIM, gimVI, and TISSUE projected onto the common raw-data embedding and min–max scaled separately by method. Expression distributions in SST and other cells are shown in main Fig. 4b.

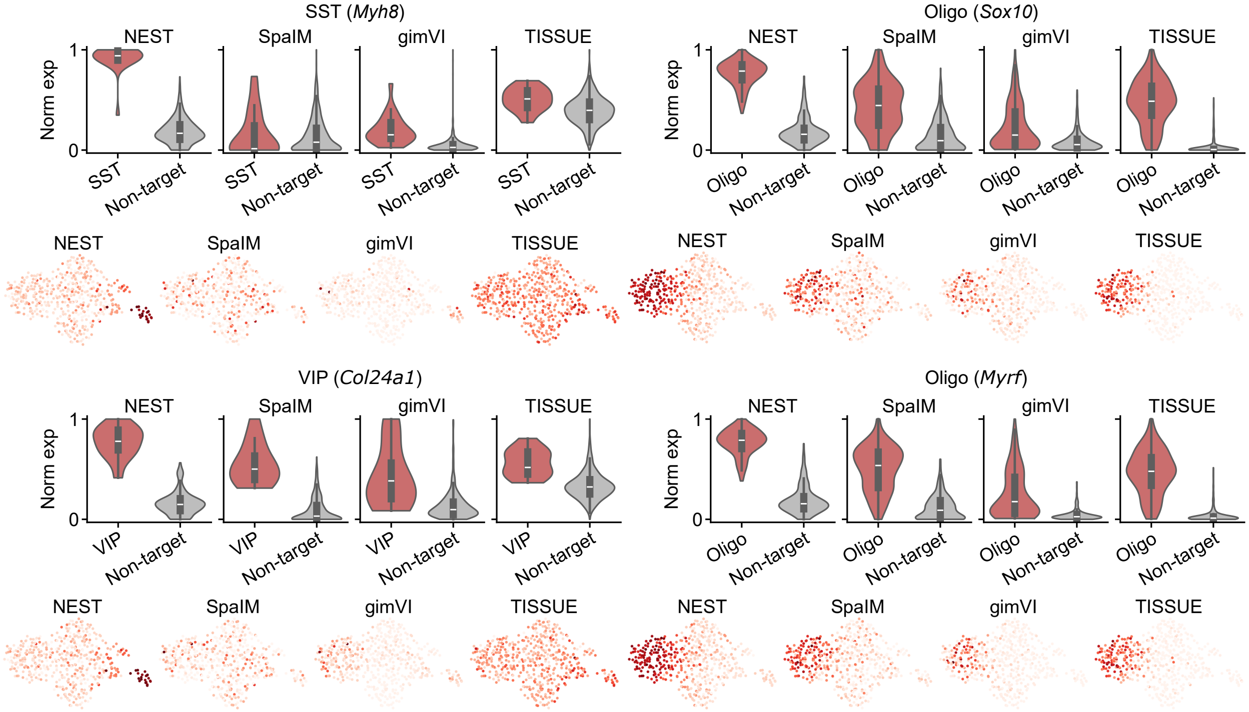


**Supplementary Fig. S4:** Additional examples of genuinely unmeasured marker-gene reconstruction in STARmap. For each gene and method, the upper violin plot compares normalized expression in the target cell type with all non-target cells, and the lower panel projects expression onto a common cellular embedding. Examples include the SST marker *Myh8*, Oligo markers *Sox10* and *Myrf*, and the VIP marker *Col24a1*.

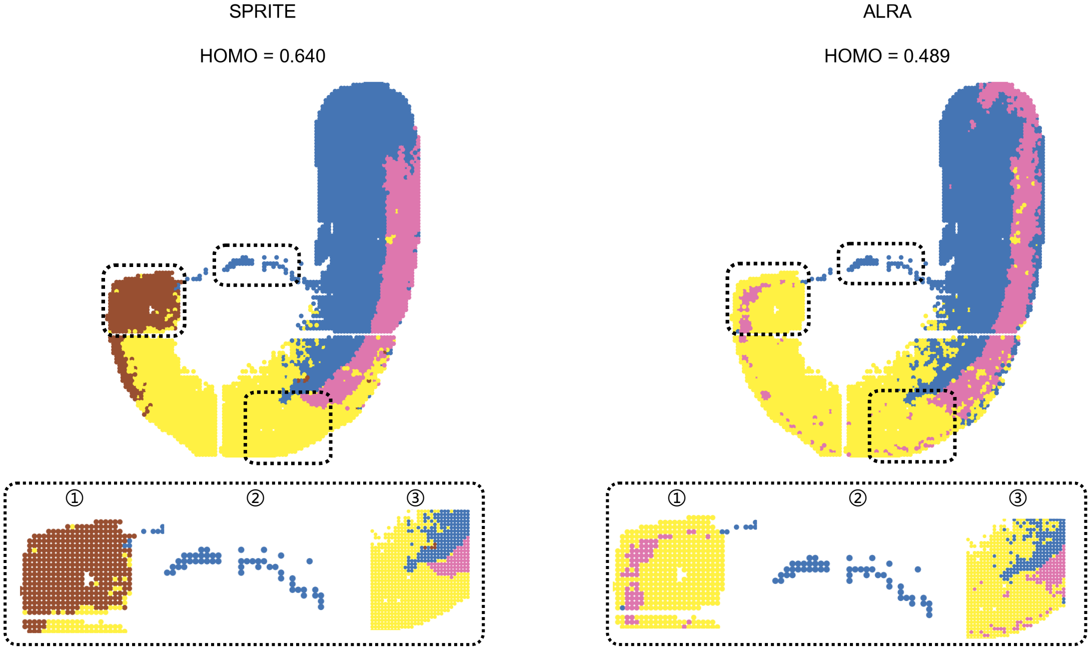


**Supplementary Fig. S5:** Additional ZESTA spatial-domain maps for SPRITE and ALRA, with homogeneity scores (HOMO) of 0.640 and 0.489 relative to `layer_annotation`, complementing main Fig. 4c. Enlargements correspond to the three regions marked in the reference annotation in main Fig. 4c.

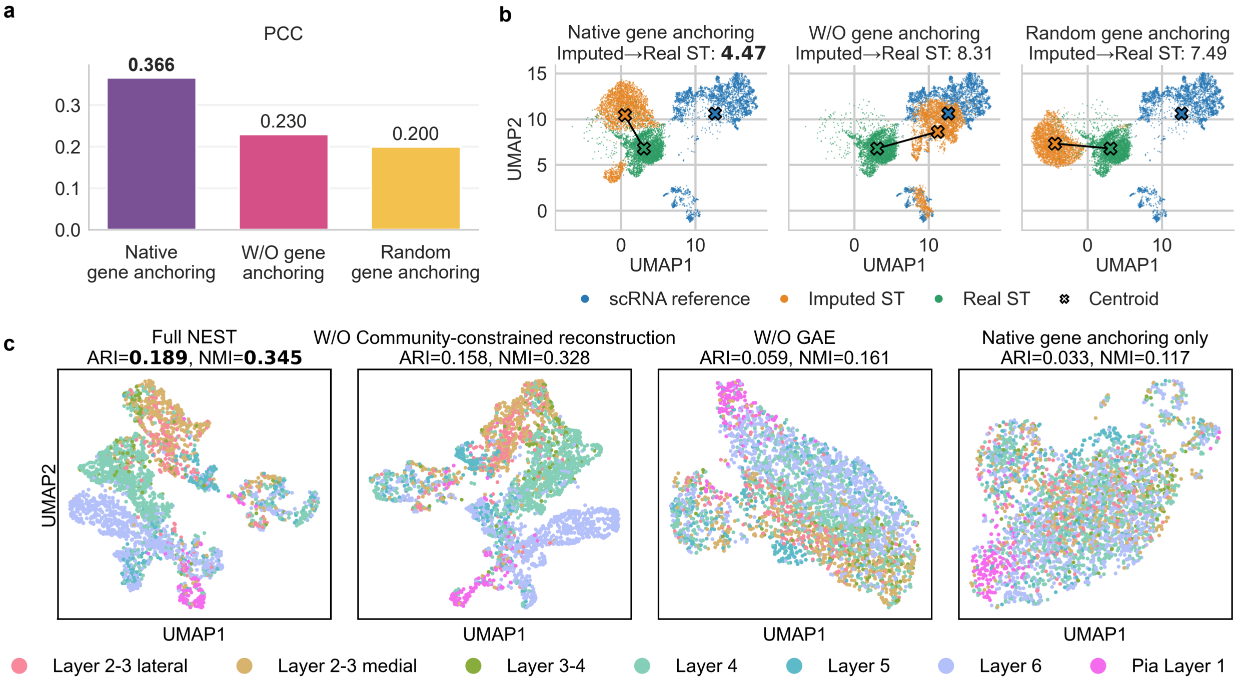


**Supplementary Fig. S6:** Ablation analysis on osmFISH. (a) Mean gene-wise PCC with native gene anchoring, without anchoring, and with random anchors. (b) Joint UMAPs of reference, observed ST, and reconstructed ST; titles report reconstructed-to-observed Euclidean centroid distances in the shared embedding. (c) Cell-type UMAPs for full NEST, an unrestricted expression graph, a nongraph autoencoder, and native anchoring alone; titles report ARI and NMI.

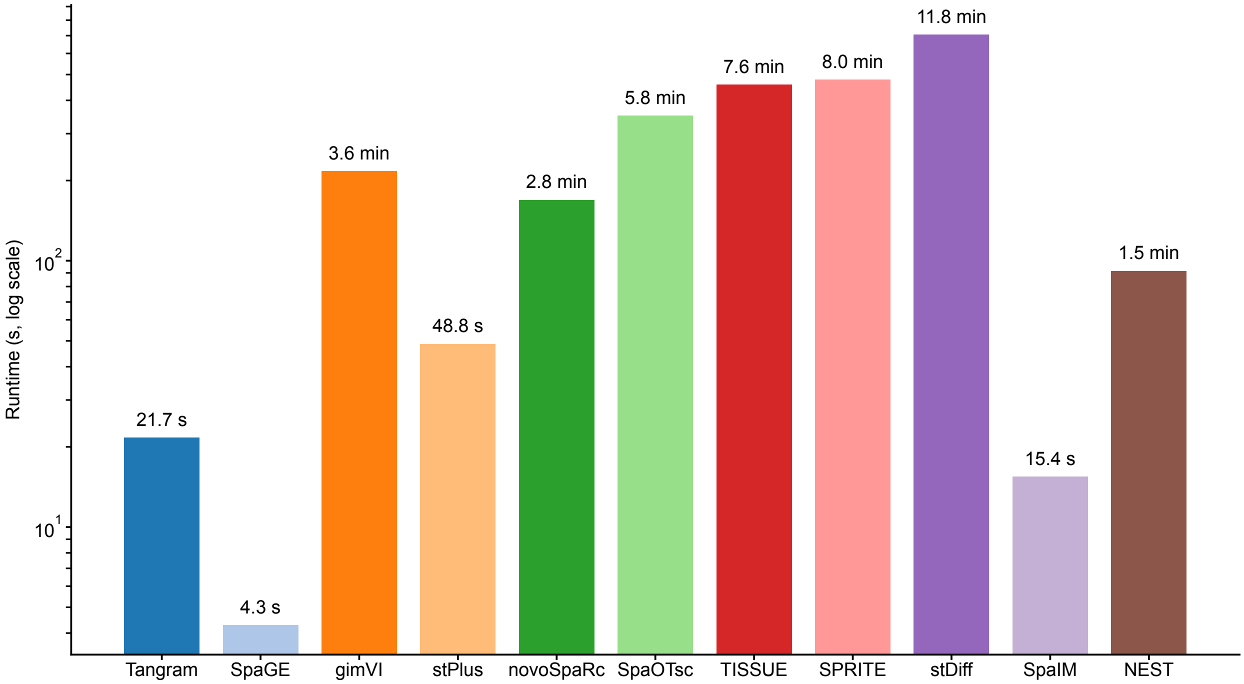


**Supplementary Fig. S7:** Runtime on the first fold of ten-fold gene cross-validation in a common MERFISH dataset. Bar labels give elapsed seconds or minutes; the vertical axis is logarithmic. NEST required 1.5 min.

**Supplementary Table S1:** Task-specific parameter settings. The common baseline is described below; overrides are applied in the stated order.

| Setting | Panel completion | Zero-entry reconstruction |
| --- | --- | --- |
| Low sparsity ($z < 0.20$) | MSE weight 1.5; latent width $\max(2, \lfloor p/3 \rfloor)$; PCA request 150; learning rate $5 \times 10^{-4}$; AE/GAE epochs 2000/4000 | Common baseline; no low-sparsity override |
| High sparsity ($z > 0.90$) | MSE weight 0.5; latent width $\max(2, \lfloor p/5 \rfloor)$; PCA request 15 | Same high-sparsity values; if $p \geq 1000$, PCA request becomes 40 and learning rate becomes $10^{-4}$ ($1000 \leq p < 4000$) or $10^{-5}$ ($p \geq 4000$) |
| Large-location override | No additional learning-rate override | If $n > 10{,}000$, learning rate $5 \times 10^{-4}$ takes precedence over sparsity/gene-count settings |
| Expression/spatial KNN query count | $\min(n, \max(10, \min(30, \lfloor n/100 \rfloor)))$ | $\min(n, k_z)$; first $k_z = 5$ if $p > 4000$ and $n > 6000$; otherwise 15 if $n > 5000$; otherwise $k_z = \min(30, 5\max(1, \lfloor 10z \rfloor))$ |
| Gene anchors | $\min(p, \max(3, \lfloor p/20 \rfloor))$ | $\min(p - 1, k_g)$; $k_g = 10$ for $p < 500$, otherwise $k_g = 10\min(10, \lfloor p/1000 \rfloor + 2)$ |
| Reference mapping neighbors | $\max(5, \lfloor m/1000 + 0.5 \rfloor)$ | Not used |
| Low-memory training trigger | $n > 80{,}000$ | $p > 4000$ or $n > 10{,}000$ |

The common baseline uses MSE weight 1, latent width $\max(2, \lfloor p/4 \rfloor)$, PCA request 40, learning rate $10^{-3}$, and 1000/2000 AE/GAE epochs. Both tasks use Adam ($\beta_1 = 0.9, \beta_2 = 0.999$), Leiden resolution 1.0, LOF contamination 0.3, ten k-means initializations, UMAP seed 0, and intermediate width $\lfloor D/2 \rfloor$. Within a community of size $c$, both tasks use $\min(c - 1, \max(1, \lfloor c/3 \rfloor))$ LOF neighbors and skip communities with $c < 4$; the pseudo-label k-means seed is 42. Training seeds are set by evaluation routines. Feature decomposition uses four chunks when enabled. Here $n$ is the ST location count, $p$ the shared training-gene count for panel completion or measured-gene count for zero-entry reconstruction, $m$ the reference cell count, and $z$ the input zero fraction before preimputation. PCA dimensions are capped at $\min(n, D) - 1$; $D = p + q$ for panel GAE inputs and $D = p$ for zero-entry inputs. Graph query counts include self before filtering; zero-entry anchors exclude the target gene.

**Supplementary Table S2:** Imaging mean normalized ranks across four metrics (PCC, SPCC, RMSE, and JS divergence), reported as mean ± sample standard deviation across datasets. Ties use the available three-decimal metric values.

| Method | Spot-level ($n = 15$) | Cell-level ($n = 8$) |
|---|---|---|
| NEST | **0.937** ± **0.117** | **1.000** ± **0.000** |
| SpaIM | 0.869 ± 0.111 | 0.807 ± 0.045 |
| gimVI | 0.483 ± 0.165 | 0.828 ± 0.058 |
| Tangram | 0.612 ± 0.125 | 0.817 ± 0.034 |
| stPlus | 0.493 ± 0.181 | 0.497 ± 0.097 |
| SpaGE | 0.511 ± 0.102 | 0.619 ± 0.029 |
| SPRITE | 0.625 ± 0.174 | 0.315 ± 0.046 |
| TISSUE | 0.608 ± 0.155 | 0.386 ± 0.051 |
| stDiff | 0.189 ± 0.091 | 0.246 ± 0.095 |
| novoSpaRc | 0.355 ± 0.139 | 0.294 ± 0.063 |
| SpaOTsc | 0.317 ± 0.171 | 0.190 ± 0.030 |

**Supplementary Table S3:** Sequencing PCC across 28 datasets: mean ± sample standard deviation ($n - 1$ denominator). Deviations describe dataset heterogeneity rather than seed variation or confidence intervals.

| Method | 10% masked | 20% masked | 25% masked | 50% masked |
|---|---|---|---|---|
| NEST | **0.559** ± **0.193** | **0.555** ± **0.190** | **0.551** ± **0.189** | **0.528** ± **0.184** |
| TISSUE | 0.554 ± 0.196 | 0.542 ± 0.193 | 0.536 ± 0.192 | 0.493 ± 0.181 |
| SPRITE | 0.554 ± 0.194 | 0.540 ± 0.189 | 0.532 ± 0.187 | 0.482 ± 0.174 |
| ALRA | 0.527 ± 0.198 | 0.502 ± 0.194 | 0.490 ± 0.188 | 0.413 ± 0.177 |

**Supplementary Table S4:** Sequencing RMSE across 28 datasets: mean ± sample standard deviation ($n - 1$ denominator). Deviations describe dataset heterogeneity rather than seed variation or confidence intervals.

| Method | 10% masked | 20% masked | 25% masked | 50% masked |
|---|---|---|---|---|
| NEST | **0.894** ± **0.191** | **0.900** ± **0.187** | **0.905** ± **0.184** | **0.936** ± **0.172** |
| TISSUE | 0.916 ± 0.187 | 0.930 ± 0.183 | 0.938 ± 0.180 | 0.985 ± 0.167 |
| SPRITE | 0.916 ± 0.184 | 0.934 ± 0.178 | 0.943 ± 0.175 | 0.998 ± 0.160 |
| ALRA | 0.938 ± 0.197 | 0.965 ± 0.190 | 0.978 ± 0.183 | 1.058 ± 0.165 |

**Supplementary Table S5:** Sequencing SPCC across 28 datasets: mean ± sample standard deviation ($n - 1$ denominator). Deviations describe dataset heterogeneity rather than seed variation or confidence intervals.

| Method | 10% masked | 20% masked | 25% masked | 50% masked |
|---|---|---|---|---|
| NEST | **0.524** ± **0.195** | **0.518** ± **0.192** | **0.513** ± **0.190** | **0.487** ± **0.182** |
| TISSUE | 0.509 ± 0.194 | 0.498 ± 0.191 | 0.492 ± 0.189 | 0.455 ± 0.176 |
| SPRITE | 0.510 ± 0.191 | 0.496 ± 0.185 | 0.488 ± 0.183 | 0.444 ± 0.169 |
| ALRA | 0.503 ± 0.193 | 0.480 ± 0.189 | 0.469 ± 0.184 | 0.396 ± 0.172 |
